# bZIP11 promotes bacterial susceptibility to *Pseudomonas syringae* and is associated with modulating late host metabolic reprogramming in *Arabidopsis*

**DOI:** 10.64898/2026.12.04.771472

**Authors:** Jamil Chowdhury, Brian Kvitko, Johannes Hanson

## Abstract

Plant bacterial pathogens affects host immunity and physiology to support infection. The sucrose-regulated transcription factor bZIP11 promotes susceptibility to Pseudomonas syringae, but its relationship with host responses during infection is unclear. We examined bacterial proliferation, bZIP11 induction, and temporal transcriptional and metabolic responses in Arabidopsis thaliana during P. syringae pv. tomato DC3000 infection. Two independent bzip11 mutant lines supported less bacterial growth, whereas induced bZIP11 overexpression increased it. Bacterial mutant comparisons linked bZIP11 induction to type III effector activity rather than coronatine, with deletion analysis implicating functions associated with the CEL and IX clusters. Metabolite responses differed little among genotypes at 8 h but diverged at 24 and 48 h, involving amino acids, organic acids, phenylpropanoid- and benzenoid-related compounds, indole- and glucosinolate-related metabolites, nucleotide-associated metabolites, and lipid-related features. Transcriptome profiles showed limited global genotype separation, with the clearest genotype-associated differences at 48 h. At this stage, the genotype-by-infection contrast showed positive enrichment of respiration, amino acid metabolism, transport and membrane trafficking, protein-turnover, immune, senescence, autophagy, and sphingolipid-related gene sets and negative enrichment of photosynthesis-related gene sets. These findings confirm that bZIP11 promotes susceptibility and identify late transcriptional and metabolic differences whose contribution to bacterial proliferation remains unresolved.

## Introduction

Plant bacterial pathogens cause disease not only by suppressing immune recognition, but also by converting host tissue into a physiologically permissive environment for colonization and growth. This shift depends on pathogen virulence factors and on host susceptibility genes, whose normal cellular functions are co-opted to support infection (Gorshkov and Tsers, 2022; Ogbuji and Agogbua, 2025; Wu et al., 2025). Because loss of such susceptibility factors can provide a useful and potentially durable form of resistance, identifying host processes that actively assist pathogen growth has become important novel resistance targets (Garcia-Ruiz et al., 2021; Gawehns et al., 2013; Xin and He, 2013). Among bacterial pathosystems, *Pseudomonas syringae* pv. tomato (Pst) DC3000 on *Arabidopsis thaliana* has provided a powerful model for dissecting how virulence is built from multiple interacting processes (Xin and He, 2013; Yao et al., 2013). Disease development in this system depends on a large repertoire of type III effectors delivered through the type III secretion system and on the phytotoxin coronatine, a jasmonic acid-isoleucine mimic that helps reconfigure host responses. Type III effectors and coronatine alter several components of host physiology, including immune signaling, hormone responses, plant water relations, and metabolism (Cunnac et al., 2009; Spoel and Dong, 2008; Wei and Collmer, 2018; Xin and He, 2013).

How bacterial pathogens acquire nutrients from living host tissue remains incompletely resolved (Fatima and Senthil-Kumar, 2015; Gentzel *et al*., 2022). The TAL effector systems, best-known examples, were found to induce host SWEET sugar exporters, illustrating how pathogens can directly reprogram host transport processes to improve nutrient availability (Chen *et al*., 2010; Streubel *et al*., 2013; Fatima and Senthil-Kumar, 2015). However, this model does not explain how pathogens lacking TAL effectors reprogram host nutrient transport to support bacterial multiplication. This suggests that bacterial pathogens may act through host transcription factors that coordinate metabolism more broadly, rather than through individual transport genes alone (Prior *et al*., 2021; Gupta *et al*., 2021).

*bZIP11* is relevant to this question because it is regulated by sucrose and controls genes involved in carbon and nitrogen metabolism (Kreisz et al., 2024; Ma et al., 2011; Rahmani et al., 2009; Weiste et al., 2017; Wiese et al., 2004). Earlier work showed that altered *bZIP11* expression through gene manipulation changes the expression of genes associated with amino acid metabolism and signaling, including *ASPARAGINE SYNTHETASE1* and *PROLINE DEHYDROGENASE2*, placing bZIP11 at an important junction between energy status and metabolic reprogramming (Hanson *et al*., 2008; Ma *et al*., 2011). More broadly, plant bZIP transcription factors are increasingly recognized as participants in biotic stress signaling, although relatively few have been mechanistically linked to host susceptibility to pathogens (Alves et al., 2013; Hanson et al., 2008; Hummel et al., 2009). It was found in several transcriptome studies in the Arabidopsis-*Pseudomonas syringae* pv. tomato (Pst) pathosystem that *bZIP11* is induced during infection in a type III effector-dependent manner (Thilmony *et al*., 2006; Truman *et al*., 2006), which was later confirmed by Prior et al. (2021). The study showed that infection with wild-type DC3000 increased *bZIP11* transcript abundance, whereas infection with the type III secretion-defective mutant Δ*hrcU* did not, supporting the view that *bZIP11* induction depends on a functional type III secretion system (Prior *et al*., 2021). Prior et al. (2021) further identified bZIP11 as a susceptibility factor during *P. syringae* infection in Arabidopsis. Inducible downregulated *bZIP11* lines exhibited reduced DC3000 growth in plant tissue, whereas inducible overexpression lines exhibited increased bacterial proliferation. These findings suggested that *bZIP11*-dependent reprogramming in host tissue favors pathogen fitness. However, the transcriptional evidence in that study came largely from inducible bZIP11 perturbation lines under uninfected conditions rather than from a direct time-resolved analysis of infected *bzip11* plants. Their transcriptomic comparisons showed that knockdown of *bZIP11* altered the abundance of multiple transporter- and immunity-related transcripts, including several UmamiT family members, thereby providing only indirect indications that bZIP11 may influence susceptibility-associated nutrient and defense pathways at the transcriptional level. Thus, while bZIP11 has been established as a susceptibility factor, whether it acts during infection mainly through nutrient-associated outputs or through broader remodeling of host defense and physiology remained unresolved.

A time-resolved analysis is needed because *P. syringae* infection changes as colonization progresses, with corresponding transcriptional, metabolic, hormonal, and organellar responses (Kim et al., 2022; Kretschmer et al., 2019; Kuźniak and Gajewska, 2024; Serrano et al., 2016). Chloroplasts are now recognized as central hubs in plant immunity because they contribute to salicylic acid- and jasmonate-related defense chemistry, redox and reactive oxygen signaling, and retrograde communication with the nucleus, while also serving as frequent targets of pathogen virulence strategies (Kuźniak and Kopczewski, 2020; Nomura et al., 2012; Rui et al., 2025; Serrano et al., 2016). In parallel, lipid remodeling generates signaling molecules such as lysophospholipids and oxylipins that can shape stress adaptation and defense-associated transcriptional outputs (Bali et al., 2023; Kuźniak and Kopczewski, 2020). Therefore, it is likely that a susceptibility regulator acting downstream of pathogen virulence may influence much more than just nutrient export alone (Kachroo et al., 2021; Littlejohn et al., 2021; Okazaki and Saito, 2014; Spoel and Dong, 2008).

In this study, we investigated the role of bZIP11 in effector-dependent susceptibility to *P. syringae* pv. tomato using independent *bzip11* mutant lines, virulence-deficient bacterial derivatives, time-resolved metabolite and transcriptome profiling, and co-expression network analysis. We focused on whether *bZIP11* induction depends on specific virulence activities and whether bZIP11 shapes susceptibility through a narrow nutrient-related program or through broader phase-dependent reprogramming of defense, chloroplast-associated functions, lipid-linked signaling, and host metabolism. We therefore tested how bZIP11 associated with type III effector activity with metabolic and defense responses during the establishment of a permissive infection state (Prior et al., 2021; Wei and Collmer, 2018; Xin and He, 2013).

## Results

### *bZIP11* is induced by *P. syringae* (Pst) type III effectors and support the bacterial proliferation in *Arabidopsis* leaves

(Prior *et al*., 2021) previously demonstrated that bZIP11 functions as a susceptibility factor during *Pseudomonas syringae* pv. tomato (Pst) DC3000 infection in 6.5-week-old Arabidopsis plants employing lines expressing estradiol-inducible *bZIP11* amiRNA lines with reduced *bZIP11* mRNA levels. To confirm and extend these findings, we employed a different set of *bzip11* mutant lines (*bZIP11*_TDNA and *bZIP11*_CRISPR) and *bZIP11*-overexpressing transgenes. We assayed at a younger growth stage (2-week-old seedlings) and used an alternative inoculation method. At 3 days post-inoculation (dpi), both *bzip11* mutant lines exhibited significantly reduced bacterial populations, approximately two-fold lower, compared with wild-type controls (Figure1). Conversely, when we induced *bZIP11* by dexamethasone (DEX) in the inducible overexpression lines (L-line and M-line), we observed a clear enhancement in Pst DC3000 growth compared to non-induced treatments. We found that bacterial titers were approximately 3.5-fold higher in the L-line and 7-fold higher in the M-line relative to non-induced controls, indicating that elevated *bZIP11* activity favors bacterial proliferation. These observations are consistent and reproducible across two independent experiments. Across the two experimental systems, reduced *bZIP11* expression restricted DC3000 growth, whereas induced *bZIP11* overexpression increased it, confirming and extending the findings of Prior et al. (2021).

Several transcriptome studies have indicated that functional type III effector (T3E) secretion is required for the induction of *bZIP11* expression in Arabidopsis leaves (Cumbie et al., 2011; Prior et al., 2021; Thilmony et al., 2006; Truman et al., 2006). However, some of the T3SS-defective mutants used in earlier studies, particularly regulatory *hrp* mutants such as *hrpS* and *hrpA*, may also affect coronatine production because the type III secretion system and coronatine biosynthesis are coordinately regulated in DC3000 (Xin and He, 2013). To confirm whether the *bZIP11* expression is regulated by T3Es or by coronatine, we inoculated plants with a T3E polymutant strain (Δ36E) lacking all 36 known effectors and coronatine production due to lack of the *cmaL* biosynthesis gene found in T3E effector cluster IX, but still capable of functional T3E delivery (Wei *et al*., 2015), a coronatine biosynthesis mutant line (Δ*cmaL*,(Worley *et al*., 2013)), and applied exogenous coronatine (1.5 μM) as recommended by (Panchal *et al*., 2016). Our data show that while the T3E and coronatine polymutant (Δ36E) did not trigger *bZIP11* expression, the Δ*cmaL* line, impaired in coronatine biosynthesis yet intact in T3E production and secretion, readily induced *bZIP11* transcripts (Figure 1B). Furthermore, exogenous application of coronatine alone was insufficient to induce bZIP11. These results indicate that *bZIP11* induction depends on T3E activity rather than coronatine under the conditions tested.

**Figure 1.**
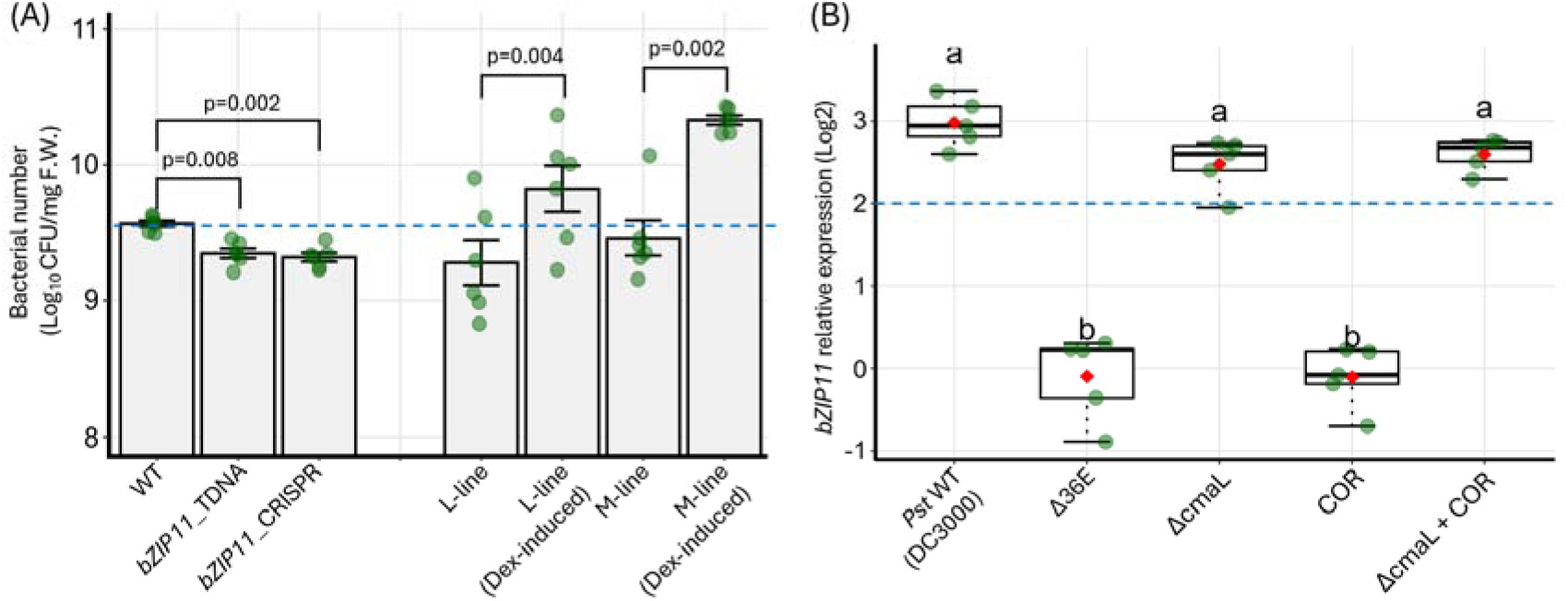
(A) *Pseudomonas syringae* pv. tomato DC3000 populations (log10 CFU mg⁻¹ leaf tissue) in Arabidopsis leaves at 3 dpi. Comparisons include *bzip11* mutant lines versus their respective wild-type controls, and Dex-inducible *bZIP11* overexpression lines (L- and M-lines) with or without 10 μM Dex treatment. Each data point (green dot) represents an individual plant (n=6 per treatment), and statistical significance was evaluated by two-way Student’s t-tests. Red dots represent averages. (B) Relative expression of *bZIP11* in Arabidopsis inoculated with the T3E polymutant (Δ36E), the coronatine mutant (Δ*cmaL*), or treated with coronatine (COR, 1.5 μM) at 24hai. Expression levels are normalized to mock-treated controls. Statistical significance was determined using Tukey’s HSD test (α = 0.05), with letters above the bars indicating statistically similar groups. Each data point (green dot) represents an individual plant (n=5 per treatment) and red dots represent mean value. Blue line indicates significant threshold cut-off induction level.

### bZIP11 induction requires functions associated with the CEL and IX type III effector clusters

We first examined *Arabidopsis* plants inoculated with Pst DC3000 strains carrying multiple T3E cluster deletions to identify the T3Es responsible for inducing bZIP11 expression. These strains included a six-cluster deletion mutant (ΔI/II/IV/CEL/IX/X), a four-cluster deletion mutant (ΔII/IV/IX/X (Wei *et al*., 2007), and a strain lacking the well-characterized effectors, Δ*avrPto*/*avrPtoB* (Namgung *et al*., 2019). Quantitative PCR (qPCR) analyses revealed that neither the ΔI/II/IV/CEL/IX/X nor the ΔII/IV/IX/X mutant significantly induced *bZIP11* expression above the defined threshold (>2 log2FC). On the other hand, the Δ*avrPto*/*avrPtoB* mutant induced bZIP11 above the defined threshold (Figure 2A). These findings suggested that at least one of the effector clusters missing in the large-deletion mutants was critical for *bZIP11* activation. To pinpoint the specific clusters involved, we next assessed *bZIP11* expression following infection with single cluster deletion mutants (ΔI, ΔII, ΔIV, ΔIX, ΔCEL, and ΔX). Among these, ΔCEL and ΔIX failed to induce *bZIP11* above the significance threshold, while the other single-cluster deletions maintained substantial induction levels (Figure 2B). In a subsequent experiment, we inoculated ΔCEL and ΔIX mutant lines with a verified bacterial population density to test whether high bacterial concentration can induce *bZIP11* in ΔCEL and ΔIX lines. When plants were inoculated at a five-fold higher concentration (3.5×10^7^CFU/mL), *bZIP11* transcript levels remained comparable to those observed under the standard inoculation method (7×10^6^CFU/mL) (Figure 2C). These results indicate that *bZIP11* activation requires functions associated with both the CEL and IX effector clusters under the conditions tested.

**Figure 2:**
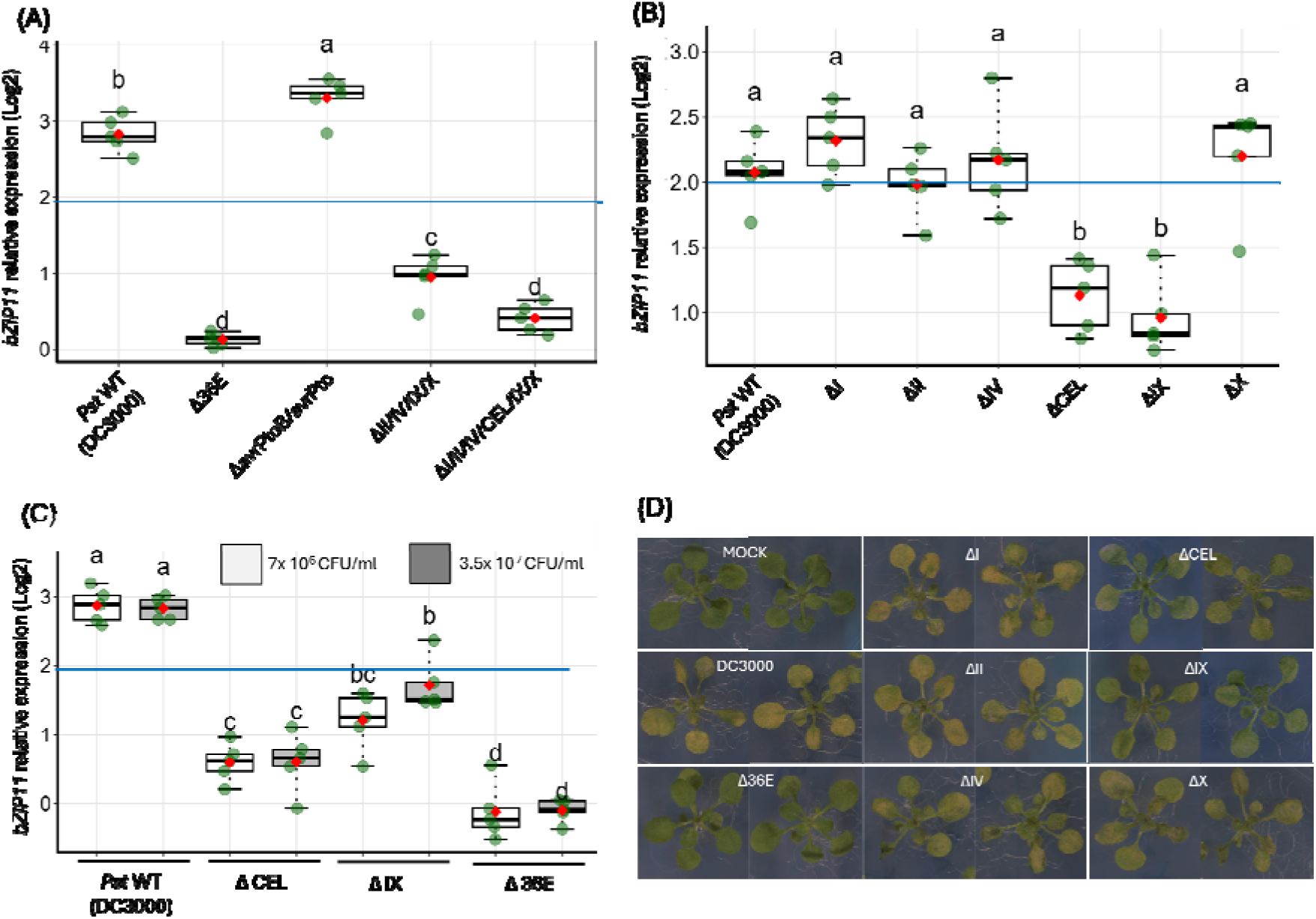
Relative expression of *bZIP11* in *Arabidopsis* inoculated with the multicluster and single cluster polymutants. (Δ36E) normalized to mock-treated controls (n=5). (A) Relative expression of *bZIP11* under the interaction with multiple cluster deletion mutants at 24 hai (B) Relative expression of *bZIP11* under interaction with single cluster deletion mutants at 24 hai. (C) Relative expression of *bZIP11* under two bacterial population densities of ΔCEL and ΔIX mutants at 24hai. (D) Plant disease phenotype under interaction with single cluster deletion mutant lines at 3 dai. Expression levels are normalized to mock-treated controls. Statistical significance was determined using Tukey’s HSD test (α = 0.05), with letters above the bars indicating statistically similar groups. Each data point (green dot) represents an individual plant (n=5 per treatment), and red dots represent the mean value. The blue line indicates significant threshold cut-off induction level.

### Late defense-, amino acid-, and lipid-associated metabolic responses clearly differ between Col-0 and bZIP11 mutants at 48h of DC3000 infection

Because *bZIP11* regulates central carbon and nitrogen metabolism and promotes DC3000 proliferation in our infection system, we next asked whether functional bZIP11 altered the metabolic response to virulent infection. For each genotype and sampling time, we calculated the DC3000 infection response relative to mock. We then removed metabolites whose response was substantially reproduced by Δ36E in Col-0, defined as a same-direction response of comparable magnitude. This filtering allowed us to focus more closely on metabolic changes associated with virulent, type III effector-dependent infection. Before comparing genotypes, we examined the main sources of variation within the metabolite dataset. Samples separated mainly by sampling time and treatment, whereas genotype made a smaller contribution (Fig. S1A). When we focused specifically on the DC3000 infection response, the 48 h samples separated most clearly from the earlier samples (Fig. S1B). These patterns indicated that infection stage dominated the overall metabolome, whereas bZIP11 influenced selected components of the metabolic response. To see where loss of *bZIP11* changed the DC3000 metabolite response, we plotted the infection response of each mutant against the response in Col-0. At 8 h, most metabolites stayed close to the diagonal, showing that Col-0 and the two *bzip11* mutants responded similarly at this early stage (Fig. 3A; Table S1). Only a small number of metabolites deviated strongly from the Col-0 pattern. By 24 h, the metabolite response began to separate more clearly between Col-0 and the mutants. A set of 16 metabolites showed consistent changes in both *bzip11* lines (Fig. 3B; Table S1). Several metabolites accumulated more strongly in Col-0, including 4-hydroxybenzoic acid, hydroxybenzoic acid glucoside, a camalexin-related unknown metabolite, hypoxanthine, and a ribose-related feature. At the same time, Col-0 showed stronger repression of LysoPC and LysoPE species, uridine 5′-monophosphate, sinapic acid, sinapyl aldehyde, kaempferol 3-O-rhamnoside, and an anhydro-sugar-like feature. Thus, by 24 h, functional *bZIP11* was associated with a mixed metabolic state: stronger accumulation of aromatic and indole-associated defense metabolites, but stronger repression of lysophospholipid- and nucleotide-related pools.

**Figure 3.**
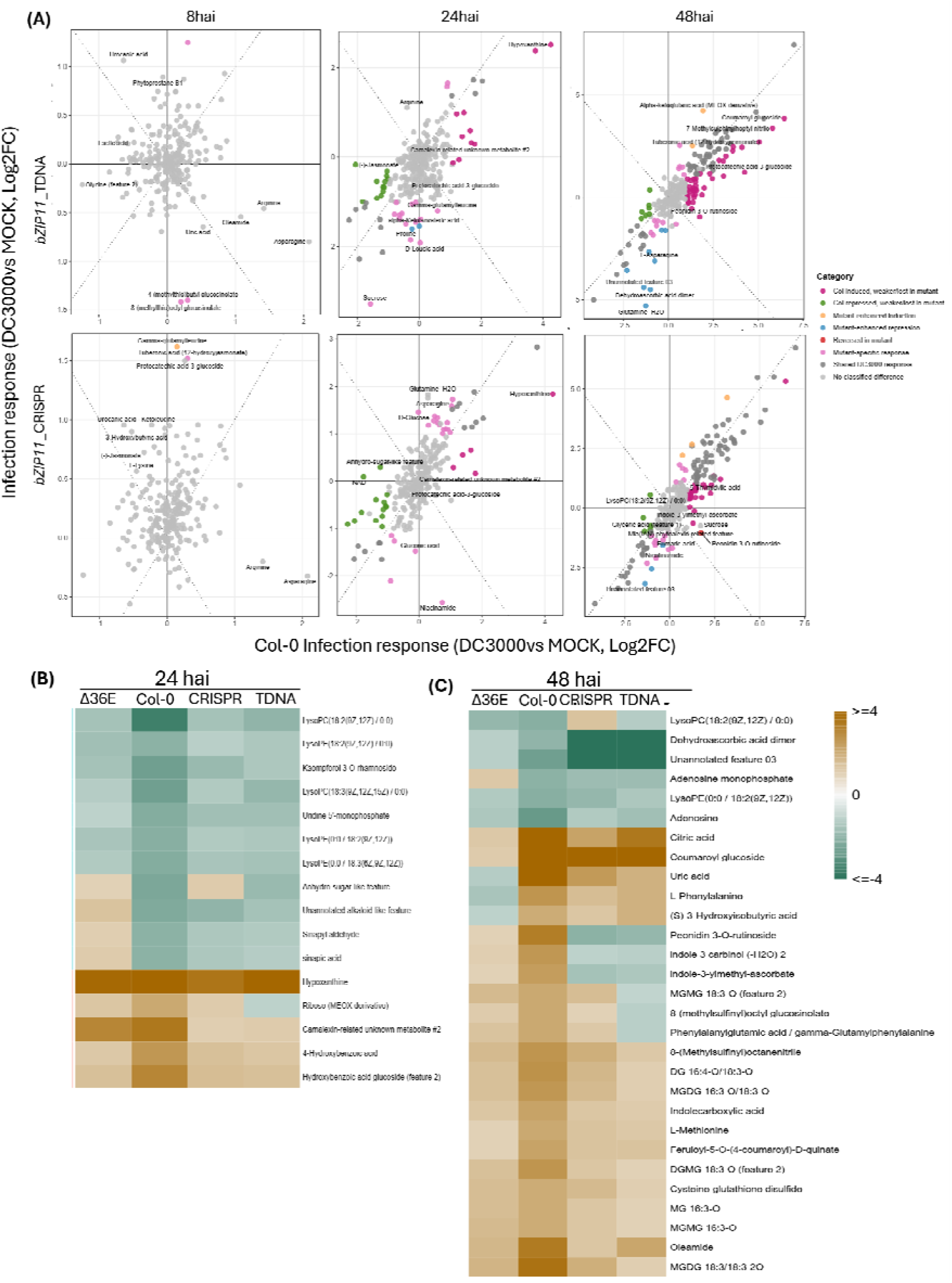
Differentially abundant metabolites during DC3000 infection in Col-0 and *bzip11* mutant lines across 8, 24, and 48 hai. (A) Metabolite infection responses in the two *bzip11* mutants plotted against the corresponding response in Col-0 at 8, 24, and 48 hai. Infection responses are shown as log2 fold change for DC3000 relative to mock. Before genotype comparison, metabolites with a sizeable same-direction response to Δ36E in Col-0 were removed. Each point represents one metabolite. Colors indicate response categories: Col-induced or Col-repressed metabolites changed strongly in Col-0 but were weaker or lost in the mutant; mutant-enhanced metabolites changed more strongly in the mutant; reversed metabolites changed in opposite directions between Col-0 and the mutant; mutant-specific metabolites changed only in the mutant; shared metabolites changed similarly in Col-0 and the mutant; and no classified difference indicates no strong category under the selected thresholds. Labeled metabolites mark prominent deviations from the Col-0 response. (B, C) Selected bZIP11-sensitive metabolites at 24 hai and 48 hai, respectively, supported by both *bzip11* mutant lines. Heatmaps show signed fold change relative to mock for Δ36E, Col-0, bZIP11_CRISPR, and bZIP11_TDNA. Brown indicates accumulation, green indicates repression, and white indicates little or no change.

The metabolic difference between Col-0 and the *bzip11* mutants became broader at 48 h. At this stage, 29 metabolites showed consistent *bZIP11*-dependent behavior across both mutant lines (Fig. 3C; Table S1). Most were induced more strongly in Col-0 than in the mutants. These included L-methionine, L-phenylalanine, citric acid, oleamide, coumaroyl glucoside, glucosinolate- and indole-related metabolites, and several lipid-associated features, including DG, DGMG, MGMG, and MGDG species. These late changes identified amino acid metabolism, defense-associated secondary metabolism, and lipid remodeling as prominent components of the bZIP11-dependent response to DC3000 infection.

Not all metabolites followed the same direction. LysoPC, LysoPE, adenosine, and adenosine monophosphate were more strongly repressed in Col-0 than in both mutants. In contrast, dehydroascorbic acid dimer and an unannotated feature were more strongly repressed in the mutants, while peonidin 3-O-rutinoside showed different behavior between the two mutant lines. These divergent responses show that bZIP11 alters specific metabolic branches rather than uniformly increasing or decreasing the infection metabolome.

In general, the metabolite data showed that functional bZIP11 shaped a defined subset of metabolic responses from 24 h onward, with the clearest and broadest differences at 48 h. These responses involved lysophospholipids, nucleotide-related metabolites, amino acids, phenylpropanoid- and benzenoid-related compounds, indole- and glucosinolate-related metabolites, and other lipid-associated features. Thus, bZIP11 did not uniformly increase or decrease the infection metabolome. Rather, it altered selected metabolic branches as infection progressed. This stage-specific metabolic divergence prompted us to ask whether corresponding changes were also evident at the transcriptional level.

### bZIP11-dependent DC3000-specific transcriptional responses reveal late metabolic, plastid, and defense-associated reprogramming

The metabolite analysis showed that bZIP11-dependent differences were limited at 8 h, emerged more clearly at 24 h, and were broadest at 48 h. We therefore asked whether this stage-specific metabolic divergence was accompanied by corresponding changes in host gene expression and whether bZIP11 reshaped the global infection transcriptome or modified selected components of the DC3000 response. Principal component analysis of variance-stabilized expression profiles showed that sample separation was driven mainly by infection time and treatment. Although treatment had a significant effect within each time point, Col-0 and the two *bzip11* mutant lines did not form strongly separated global clusters (Fig. S2). Thus, bZIP11 did not dominate the overall transcriptome structure but appeared to modify selected parts of the DC3000 response. Because global transcriptome structure can obscure coordinated but more localized changes among functionally related genes, we performed a threshold-free GSEA using the bZIP11-dependent DC3000-specific contrast. This contrast compared the DC3000-specific response in Col-0 with the average DC3000-specific response in the two *bzip11* mutant lines. Positive enrichment therefore indicates processes shifted toward the functional *bZIP11* background, whereas negative enrichment indicates processes shifted toward the *bzip11* mutant side of the contrast (Fig. 4A; Table S2). The GSEA profile was strongly time-dependent. At 8 h, enriched terms were limited and included ribosome-associated categories. At 24 h, negative enrichment of oxygen- and hypoxia-related terms suggested an emerging divergence in the *bZIP11*-dependent response. The clearest separation occurred at 48 h, where functional *bZIP11* was associated with positive enrichment of aerobic respiration, oxidative phosphorylation, Golgi vesicle transport, transporter activity, proteasome-related terms, amino acid biosynthesis, protein processing in the endoplasmic reticulum, and plant-pathogen interaction pathways. In contrast, photosynthesis, photosynthetic light reaction, thylakoid and plastid membrane terms, and photosynthesis-antenna protein pathways were negatively enriched. Together, these results point to a late infection-state shift away from photosynthetic and plastid-associated programs and toward respiration, transport, protein turnover, amino acid metabolism, and defense-related processes.

**Figure 4.**
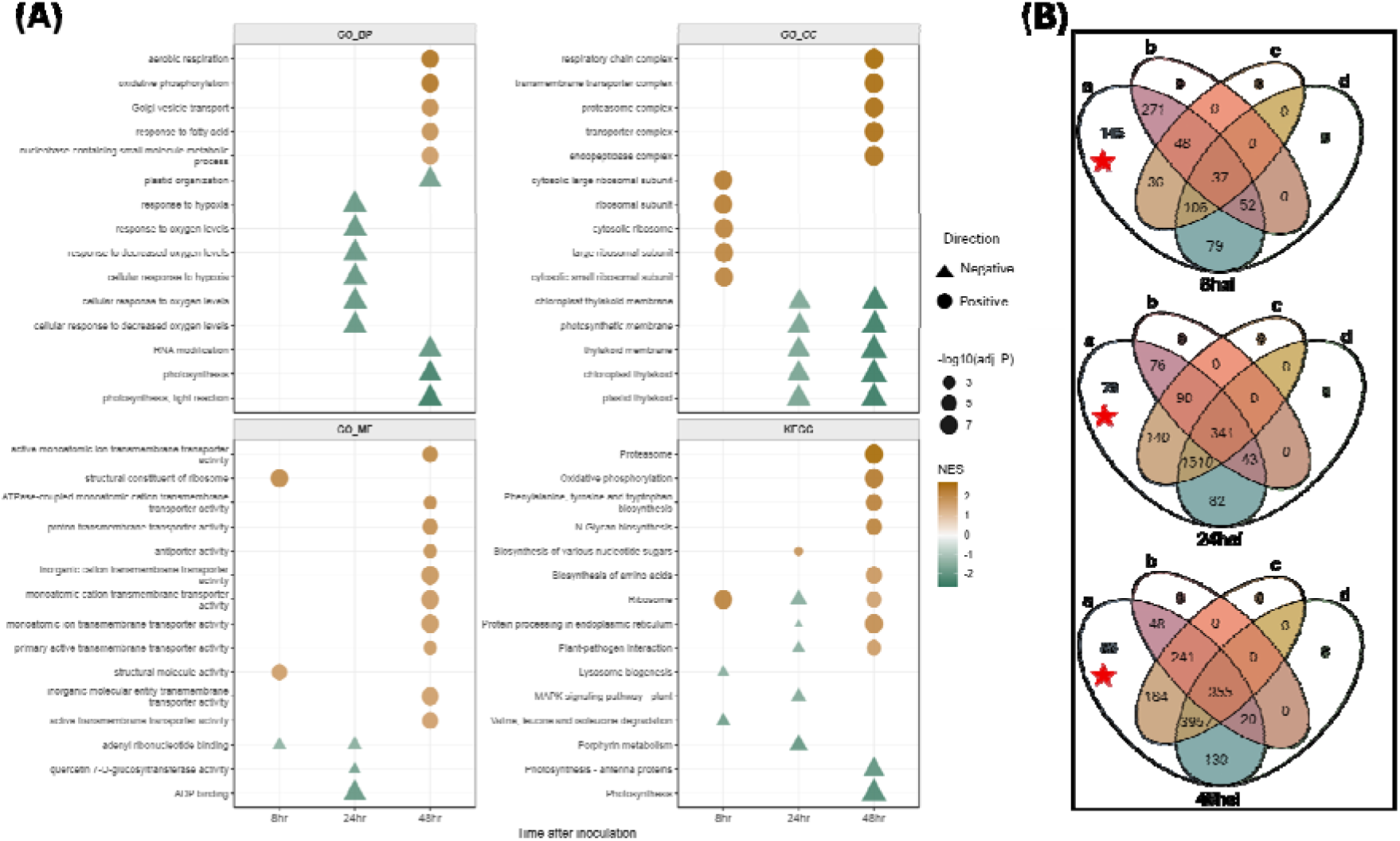
*bZIP11*-dependent DC3000-specific transcriptional responses are associated with late metabolic, plastid, and defense-related reprogramming. (A) Gene set enrichment analysis (GSEA) of the *bZIP11*-dependent DC3000-specific contrast across 8, 24, and 48 h after inoculation. This contrast compares the DC3000-specific response in Col-0 with the average DC3000-specific response in the two *bzip11* mutant lines. Positive normalized enrichment scores (NES) indicate terms enriched among genes with stronger DC3000-specific responses in functional *bZIP11* Col-0, whereas negative NES values indicate terms enriched toward the *bzip11* mutant side of the contrast. Dot color represents NES, dot size represents −log10 adjusted P value, and point shape indicates enrichment direction. (B) Comparative candidate selection of Col-0/DC3000-responsive genes at 8, 24, and 48 h. Genes were first selected if they showed a strong response in Col-0 during DC3000 infection relative to mock. Genes were then excluded if they showed a sizeable same-direction response in Col-0 infected with Δ36E or in either *bzip11* mutant line infected with DC3000. The four Venn sets are: a, Col-0/DC3000 candidate response; b, genes excluded because of a shared Col-0/Δ36E response; c, genes excluded because of a shared bZIP11_CRISPR/DC3000 response; and d genes excluded because of a shared bZIP11_TDNA/DC3000 response. The red star marks the a-only region, representing genes retained as Col-0/DC3000-specific candidates at each time point.

To complement the pathway-level GSEA and identify individual genes contributing to the bZIP11-dependent response, we used a comparative candidate-selection approach. Genes were first required to show strong differential expression in Col-0 during DC3000 infection relative to mock and were then excluded if they showed a sizeable same-direction response in either *bzip11* mutant or in Col-0 infected with Δ36E. This retained 145 candidate genes at 8 h, 79 at 24 h, and 86 at 48 h (Fig. 4B; Table S3). Most retained candidates were downregulated in Col-0/DC3000, with 106, 66, and 67 downregulated genes at 8, 24, and 48 h, respectively. The candidate sets showed little overlap across time, indicating that bZIP11-associated DC3000-specific transcriptional effects are largely stage-specific. Heatmaps of these genes confirmed the selection pattern: strong responses in Col-0/DC3000, but weaker, opposite, or attenuated responses in CRISPR, TDNA, and/or Col-0/Δ36E contrasts (Fig. S3–S5; Table S3).

The retained candidates provided gene-level examples of the processes highlighted by GSEA. At 8 h, Col-0-specific induction included the amino acid transporter family genes *UMAMIT26/AT1G11460* and *UMAMIT19/AT1G21890*, together with defense-associated genes such as the defensin-like gene *AT4G22230* and the thaumatin-like gene *GCTLP1/AT5G02140*. Auxin-associated genes were also present, including *SAUR27/AT3G03840* and *SAUR38/AT2G24400*, suggesting that early *bZIP11*-dependent responses may intersect with hormone-responsive growth or stress signaling. In the same time window, *GLN1;5/AT1G48470*, which encodes a cytosolic glutamine synthetase, was strongly repressed in Col-0/DC3000 but not similarly repressed in the mutant or Δ36E contrasts. At 24 h, the strongest induced candidate was *CIPK11/SIP4/AT2G30360*, a CBL-interacting protein kinase linked to ion/proton transport and ABA-related signaling. Other 24 h candidates included the antimicrobial thionin *THI2.1/AT1G72260* and the ABC transporter gene ABCG28/AT5G60740, whereas *PLP8/AT4G29800*, *HSFA6B/AT3G22830*, and the auxin transport/homeostasis-associated gene *PILS7/AT5G65980* were among the repressed candidates.

By 48 h, the candidate list connected more directly with the late GSEA profile. KFB39/KMD3/AT2G44130 was strongly induced in Col-0/DC3000 and encodes an F-box/KMD-family protein linked to phenylalanine ammonia-lyase stability and phenylpropanoid regulation. Other induced candidates included the amino acid transporter *AtAvt6C/AT3G56200*, the sulfur deficiency-induced gene *SDI1/AT5G48850*, the TIR-NLR disease-resistance gene *DM10/AT5G58120*, and the stress-associated chaperone *HSP26.5/AT1G52560*. Conversely, several repressed 48 h candidates were associated with organelle dynamics, lipid or membrane remodeling, and trafficking, including *PMD2/AT1G06530*, *GDPD3/AT5G43300*, *EXO70H7/AT5G59730*, *EXO70H2/AT2G39380*, and the immune-associated kinase *PBL15/SGN1/AT1G61590*. The retained genes linked bZIP11-dependent transcriptional responses with amino acid transport, auxin-responsive genes, organelle and photosynthetic functions, membrane trafficking, defense signaling, and stress-associated metabolism.

### Type III-dependent infection genes form time-structured modules with late bZIP11-sensitive immune and metabolic signals

The GSEA and candidate-gene analyses showed that *bZIP11*-dependent transcriptional effects were strongest late in infection, but it did not show whether these genes belonged to coordinated infection programs. We therefore used WGCNA to organize Type III-dependent DC3000-responsive genes into co-expression modules and to ask whether *bZIP11*-sensitive genes were concentrated within particular infection phases. The network was built from 5,294 genes detected across the 8, 24, and 48 h candidate lists, using only DC3000-infected samples (Fig. 5A; Table S4).

**Figure 5.**
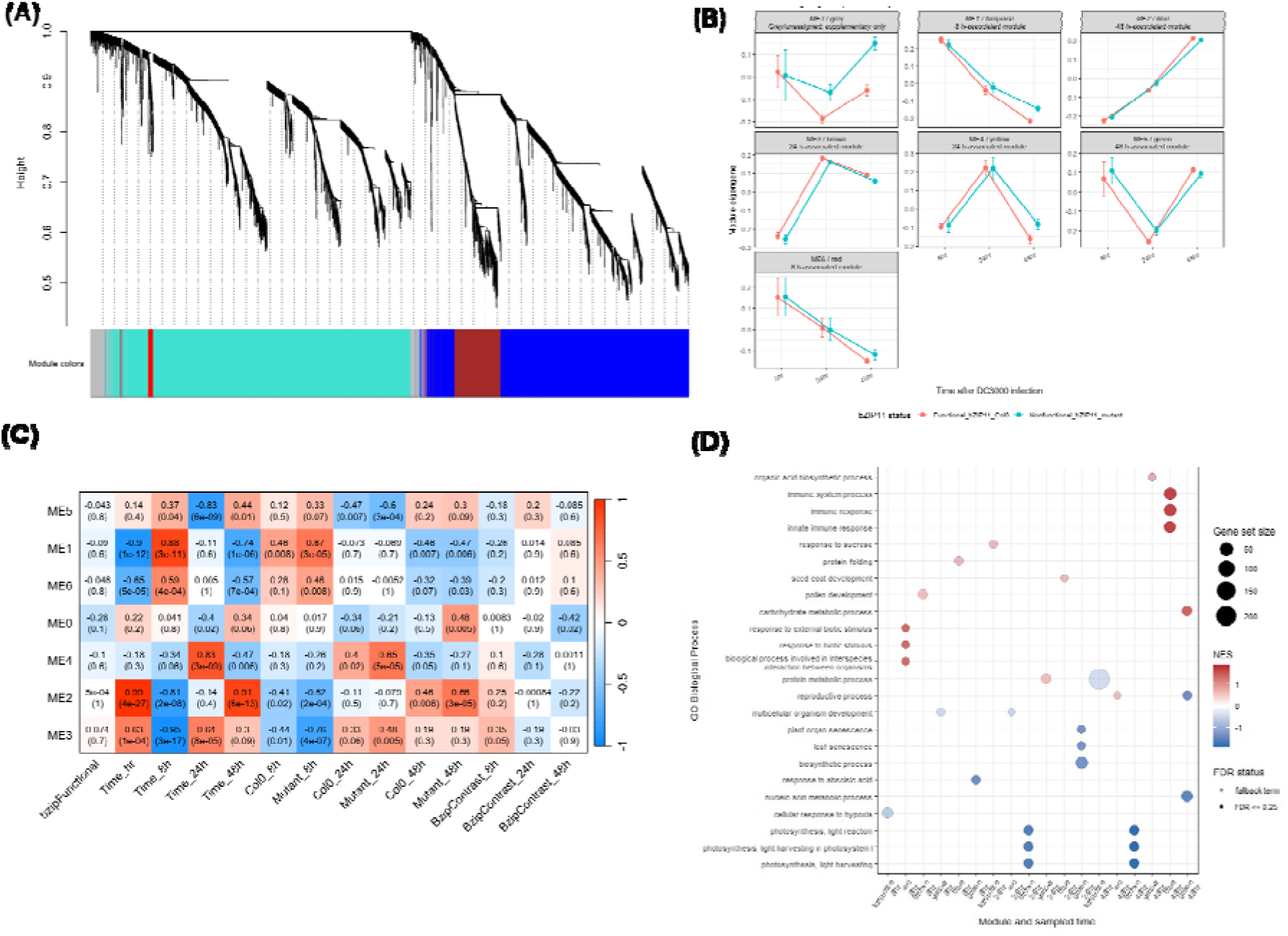
Co-expression analysis of Type III-dependent DC3000-responsive genes. (A) Gene dendrogram and module assignments from a signed WGCNA network built using Type III-dependent DC3000-responsive genes across 8, 24, and 48 h after inoculation. Module colors are shown below the dendrogram. (B) Module eigengene patterns across infection time for functional bZIP11 Col-0 and the combined *bzip11* mutant group. Points show mean module eigengene values and error bars show SE. (C) Module-trait correlations between module eigengenes and time-, genotype-, and contrast-based traits. Values indicate Pearson correlation coefficients, with P values in parentheses. (D) Time-specific *bZIP11*-effect GO-GSEA within modules. Dot color indicates normalized enrichment score (NES), dot size indicates gene set size, and pale points indicate fallback terms that did not pass the plotted FDR threshold.

Hierarchical clustering separated these genes into six main modules and one gray, unassigned group. The largest modules were turquoise and blue, with 2,379 and 1,748 genes, respectively, followed by brown, yellow, green, and red modules (Fig. 5A; Table S4). The module eigengene profiles showed that the network was organized mainly by infection time rather than by *bZIP11* status. Turquoise and red were most strongly associated with 8 h, brown and yellow with 24 h, and blue with 48 h. The green module showed a low 24 h state followed by a rebound at 48 h, and was therefore treated as a late-associated module (Fig. 5B,C; Table S5). bZIP11 itself was placed in the turquoise module, but with modest module membership, indicating it was not a dominant co-expression hub within this network (Table S5).

Consistent with the PCA and DEG results, module-trait correlations showed strong time effects but only modest module-level separation between Col-0 and the *bzip11* mutants. Module-level time-by-bZIP11 tests did not support a simple model in which *bZIP11* defines whole co-expression modules. Instead, the *bZIP11* signal became clearer at the gene level. Across all WGCNA genes, 4,593 genes showed a significant time effect, whereas 146 showed an additive bZIP11 effect and 82 showed a time-by-bZIP11 interaction. Time-specific tests were especially informative: no genes showed significant Col-0 versus mutant differences at 8 h, only five did so at 24 h, but 870 genes were significant at 48 h (TableS7 and TableS8). Most of these 48 h bZIP11-sensitive genes were located in the blue and turquoise modules, with smaller contributions from brown, green, yellow, and red modules. Thus, bZIP11 modified selected genes within time-structured infection modules, most clearly at 48 h, rather than defining a separate global transcriptional program.

We next used time-specific bZIP11-effect GSEA to ask which biological processes were enriched among genes showing stronger Col-0- or mutant-biased expression within each module and time point. The strongest interpretable signal appeared in the 48 h blue module, where immune system process, immune response, and innate immune response were positively enriched, indicating enrichment among genes higher in functional bZIP11 Col-0 at 48 h (Fig. 5D; Table S9). KEGG analysis supported this late immune and membrane-remodeling signal, with positive enrichment of plant-pathogen interaction and sphingolipid metabolism in the 48 h blue module (Table S9). In contrast, photosynthesis and light-harvesting terms tended to show negative enrichment in several module-time combinations, including the brown module at 24 and 48 h. These patterns are consistent with the preceding GSEA result, where functional bZIP11 was associated with a late shift away from photosynthetic programs and toward immune, transport, protein-turnover, and metabolic remodeling.

Module-level enrichment provided a broader biological context for these *bZIP11* effects. The early turquoise module was enriched for plastid organization and photosynthesis-related processes, while the 24 h brown module was strongly associated with jasmonic acid response and jasmonate signaling. The 24 h yellow module was enriched for photosynthesis, starch and glucan metabolism, and chlorophyll biosynthesis. By contrast, the 48 h blue module was enriched for leaf senescence, ubiquitin-dependent protein catabolism, programmed cell death, autophagy, protein processing, and sphingolipid metabolism (Table S10, S11). Thus, the network shows that *bZIP11*-sensitive genes are part of a wider time-dependent infection response, beginning with an early plastid-associated program, followed by a 24 h phase involving jasmonate signaling and photosynthesis, and ending with a late phase linked to immunity, senescence, protein turnover, and lipid-associated processes.

We also constructed a focused network of priority *bZIP11*-sensitive genes using time-specific significance, module membership, and Col-0 versus mutant effect size as a supporting visualization. This network was dominated by 48 h nodes, especially from the blue, brown, and turquoise modules, and showed dense positive co-expression within modules (Fig. S6). Several highly connected or highly ranked nodes were linked to jasmonate/lipid signaling, defense, transport, organelle function, and secondary metabolism, including *LOX3*, *BSMT1*, *ESP*, *EDS1*, *CIPK1*, *LOL2*, *UGT84A1*, *CRR1*, and *JMJ30*. However, this network should be interpreted as a focused map of co-expressed bZIP11-sensitive candidates, not as evidence of direct regulation by bZIP11. Module and GSEA analyses therefore locate the strongest *bZIP11*-associated transcriptional effects within late, type III-dependent infection modules.

## Discussion

Plant susceptibility to bacterial pathogens is often discussed as if the pathogen’s primary objective is suppression of immunity. In the Arabidopsis–DC3000 interaction, bZIP11 promoted bacterial growth without globally reorganizing the host response. Instead, the gene-expression, co-expression, and metabolite data linked functional bZIP11 to a late disease-associated shift from plastid/photosynthetic functions toward metabolic remodeling, protein turnover, lipid-associated changes, and reactive immune signaling. This is consistent with the study by Prior et al. (2021), where reduced *bZIP11* expression restricted bacterial growth and *bZIP11* overexpression promoted pathogen proliferation. In the present work, this susceptibility phenotype was reproduced using independent *bzip11* mutant lines and inducible *bZIP11* overexpression lines, in a different plant growth stage and inoculation system. Thus, we confirm the previously reported role of *bZIP11* in promoting DC3000 growth. The more important question is how this host transcription factor contributes to infection. The combined gene expression, co-expression, and metabolite data suggest that *bZIP11* does not act as a broad master regulator of the whole infection response. Instead, functional bZIP11 appears to favor a later disease-associated state in which infected tissue shifts from a plastid/photosynthetic program towards stronger metabolic remodeling, protein turnover, lipid-associated changes, and reactive immune signaling.

The induction of *bZIP11* by DC3000 was associated with type III effector activity rather than coronatine. Coronatine is an important virulence factor in DC3000 and is known to promote disease by interfering with hormone-regulated defense pathways, particularly through jasmonate mimicry and antagonism with salicylic acid-associated responses (Brooks et al., 2005; Spoel and Dong, 2008; Xin and He, 2013). However, coronatine alone did not induce *bZIP11* in our system, and the coronatine-deficient Δ*cmaL* mutant still induced *bZIP11* expression. In contrast, the Δ36E strain, which lacks the known type III effector repertoire, failed to induce *bZIP11*. This result is consistent with earlier transcriptome studies showing that *bZIP11* induction requires functional type III secretion (Prior et al., 2021; Thilmony et al., 2006; Truman et al., 2006), but extends those studies by separating *bZIP11* induction from coronatine activity. The cluster-deletion analysis further localized the requirement for *bZIP11* induction to functions associated with the CEL and IX clusters. However, these experiments do not resolve whether the phenotype reflects individual effectors, combinations of effectors, or downstream host processes. The failure of both deletion strains to induce *bZIP11* nevertheless provides a defined starting point for identifying the responsible virulence activities.

The metabolite and transcriptome data independently indicate that the effect of bZIP11 is strongly dependent on infection stage. At 8 h, bZIP11-dependent pathway enrichment was limited, and the metabolite response was largely similar between Col-0 and the two *bzip11* mutants. By 24 h, differences began to emerge. By 48 h, the bZIP11-associated differences became much clearer in both the transcriptome and the metabolome. The later divergence identifies when genotype-associated molecular differences are most apparent, but does not determine when bZIP11 first contributes to infection. Instead, bZIP11 appears to modify selected late responses within the broader effector-dependent infection program. This fits with the known role of bZIP11 as a sucrose-regulated S1 bZIP transcription factor involved in carbon and nitrogen metabolism, amino acid metabolism, trehalose metabolism, and low-energy responses (Hanson et al., 2008; Hummel et al., 2009; Ma et al., 2011; Rahmani et al., 2009; Weiste et al., 2017; Wiese et al., 2004). Rather than creating the infection program, bZIP11 appears to modify how infected cells progress through that effector-induced program.

Gene-set analysis separated plastid/photosynthetic functions from late disease-associated remodeling. In the absence of functional bZIP11, infected tissue may retain more of a plastid/photosynthetic program, whereas functional bZIP11 is associated with a stronger transition into late infection-associated remodeling. At 48 h, the genotype-by-infection contrast showed negative enrichment of gene sets related to photosynthesis, light reactions, thylakoids, plastid membranes, and antenna proteins, and positive enrichment of gene sets associated with respiration, oxidative phosphorylation, transporter activity, amino acid biosynthesis, protein processing, proteasome function, vesicle transport, and plant-pathogen interactions. These findings describe transcriptional differences; photosynthetic performance, respiratory flux, and organelle function were not measured directly. Chloroplasts are not only sites of photosynthesis; they also contribute to defense signaling, redox balance, salicylic acid- and jasmonate-related metabolism, and retrograde communication with the nucleus (Kachroo et al., 2021; Kuźniak and Kopczewski, 2020; Littlejohn et al., 2021; Nomura et al., 2012; Serrano et al., 2016). Therefore, the bZIP11-associated shift away from plastid/photosynthetic terms should not be viewed only as a loss of photosynthesis. It may reflect a broader change in the physiological identity of infected tissue.

The co-expression network also supports this view. The type III-dependent DC3000-responsive genes were organized mainly by time. Early modules were enriched for plastid organization and photosynthesis-related processes, while the 24 h modules captured a transitional state involving jasmonate signaling, photosynthesis, starch and glucan metabolism, and chlorophyll biosynthesis. By 48 h, the blue module was enriched for senescence, programmed cell death, autophagy, ubiquitin-dependent protein catabolism, protein processing, and sphingolipid metabolism. Thus, the network did not reveal a separate *bZIP11*-centred module. Instead, it showed that bZIP11-sensitive genes are embedded within time-structured infection modules. bZIP11-sensitive genes were therefore embedded within time-structured infection modules, consistent with a selective late role rather than global reorganization of the DC3000 transcriptome.

Although the late immune enrichment might suggest stronger defense in Col-0, this interpretation conflicts with the bacterial-growth phenotype. Late immune-gene expression can reflect greater pathogen burden, tissue damage, or delayed stress responses; the observed signature may therefore represent reactive disease-associated defense rather than effective resistance. In this study, the late immune enrichment occurred together with senescence, autophagy, protein catabolism, lipid remodeling, and metabolic changes, suggesting that the response is part of a broader disease-associated state rather than a simple protective immune activation. The metabolite data support this interpretation that the functional bZIP11 altered selected metabolic branches from 24 h onward, with the broadest differences at 48 h. At 24 h, Col-0 showed stronger accumulation of aromatic and indole-associated defense metabolites, but also stronger repression of *LysoPC*, *LysoPE*, nucleotide-related metabolites, sinapic acid, sinapyl aldehyde, and kaempferol 3-O-rhamnoside. At 48 h, several amino acids, organic acids, phenylpropanoid or benzenoid compounds, indole- and glucosinolate-related metabolites, and lipid-associated features changed more strongly in Col-0 than in the *bzip11* mutants. These included L-methionine, L-phenylalanine, citric acid, coumaroyl glucoside, glucosinolate- and indole-related metabolites, and several DG, DGMG, MGMG, and MGDG species. At the same time, LysoPC, LysoPE, adenosine, and adenosine monophosphate were more strongly repressed in Col-0. This mixed pattern suggests metabolic rebalancing rather than a single directional response. One possibility is that bZIP11-associated host regulation creates an environment favorable to bacterial growth. Alternatively, greater bacterial proliferation may produce some of the late molecular differences. Both processes could contribute, and the present design does not establish their relative importance.

The lipid-related transcript and metabolite changes were also consistent with this hypothesis. Although the mechanism remains unresolved, the result links transcriptomic signals for sphingolipid and membrane processes with changes in lysophospholipids and other lipid-associated metabolites. Sphingolipids are structural components of membranes and also act as signaling molecules involved in plant immunity, cell death, and stress responses (Berkey et al., 2012; Zeng and Yao, 2022). In parallel, chloroplast-derived and membrane-derived lipids can contribute to hormone signaling, oxylipin production, and defense-associated communication (Kuźniak and Gajewska, 2024; Okazaki and Saito, 2014). The stronger lipid and membrane signal in the functional bZIP11 background therefore may represent part of the same late tissue transition: loss of a stable photosynthetic state, increased membrane remodeling, and activation of stress and immune-associated lipid pathways. At present, this should be treated as a hypothesis, but it is a useful one because it links the transcriptome and metabolome layers.

### Limitations

The present data identify bZIP11-associated infection states, but they do not distinguish direct bZIP11 targets from indirect effects caused by altered infection progression. This distinction is especially important because bZIP11 is regulated not only transcriptionally but also translationally through sucrose-sensitive upstream open reading frames (Rahmani et al., 2009; Wiese et al., 2004). The effector-cluster analysis identifies CEL and IX as important for *bZIP11* induction, but the responsible effector or effector combination remains unknown. The metabolite data also provide a targeted view of metabolic change rather than a complete flux-based picture of nutrient movement. In addition, differences in bacterial abundance between Col-0 and the *bzip11* mutants may themselves contribute to the observed metabolite profiles. Isotope-labeling, nutrient-flux, and apoplastic metabolite analyses could further distinguish host metabolic reprogramming from pathogen-driven nutrient consumption and test whether the late bZIP11-associated state alters nutrient availability to DC3000. Future work should therefore test individual CEL and IX effectors, use *bZIP11* promoter and protein-reporter lines to follow bZIP11 activation during infection, and identify direct bZIP11 targets using ChIP-seq, DAP-seq, or related approaches. Integrated transcriptome–metabolome analysis could further identify gene–metabolite modules altered in the *bzip11* mutants. Isotope-labeling, nutrient-flux, and apoplastic metabolite analyses could help distinguish host metabolic reprogramming from pathogen-driven nutrient consumption and test whether the late bZIP11-associated state alters nutrient availability to DC3000.

## Conclusion

bZIP11 acts as a stage-specific susceptibility factor during Arabidopsis infection by *Pseudomonas syringae* pv. tomato DC3000. Loss of bZIP11 restricted bacterial proliferation, whereas overexpression of *bZIP11* enhanced it. *bZIP11* induction depended on type III effector activity rather than coronatine, and the cluster-deletion analysis localized this requirement to functions associated with the CEL and IX clusters. The metabolic and transcriptional effects of bZIP11 were limited early in infection but became pronounced by 48 h. At this stage, functional bZIP11 was associated with reduced plastid and photosynthetic programs and stronger responses involving respiration, amino acid metabolism, protein turnover, membrane and lipid remodeling, senescence, and immune-related processes. The weaker or altered late response in the *bzip11* mutants, together with their reduced bacterial growth, suggests that these selective changes in host physiology contribute to bZIP11-mediated susceptibility. Identifying the responsible effectors and direct bZIP11 targets and determining whether these late changes alter nutrient availability to DC3000, will be necessary to establish the underlying mechanism.

## Experimental Procedures

### Plant materials, bacterial strains and growth conditions

Arabidopsis thaliana Columbia-0 (Col-0) was used as the wild-type control. The *bzip11* T-DNA insertion line SALK_018229 was obtained from the Nottingham Arabidopsis Stock Center (NASC), and the *bzip11* CRISPR line was kindly provided by Dr Christoph Weiste (University of Würzburg, Germany) and developed as described in Kreisz et al. (2024). All genotypes were maintained in the Col-0 background. For seed multiplication, plants were grown in a controlled glasshouse at approximately 22°C and 70% relative humidity, and inflorescences were bagged before seed set to prevent cross-contamination between lines. *Pseudomonas syringae* pv. tomato strains used in this study are listed in Table 1. Strains were maintained on King’s B medium supplemented with rifampicin (50 µg mL^-1) and additional antibiotics as required for individual mutant backgrounds, following the selection markers reported in the original publications.

**Table 1.**
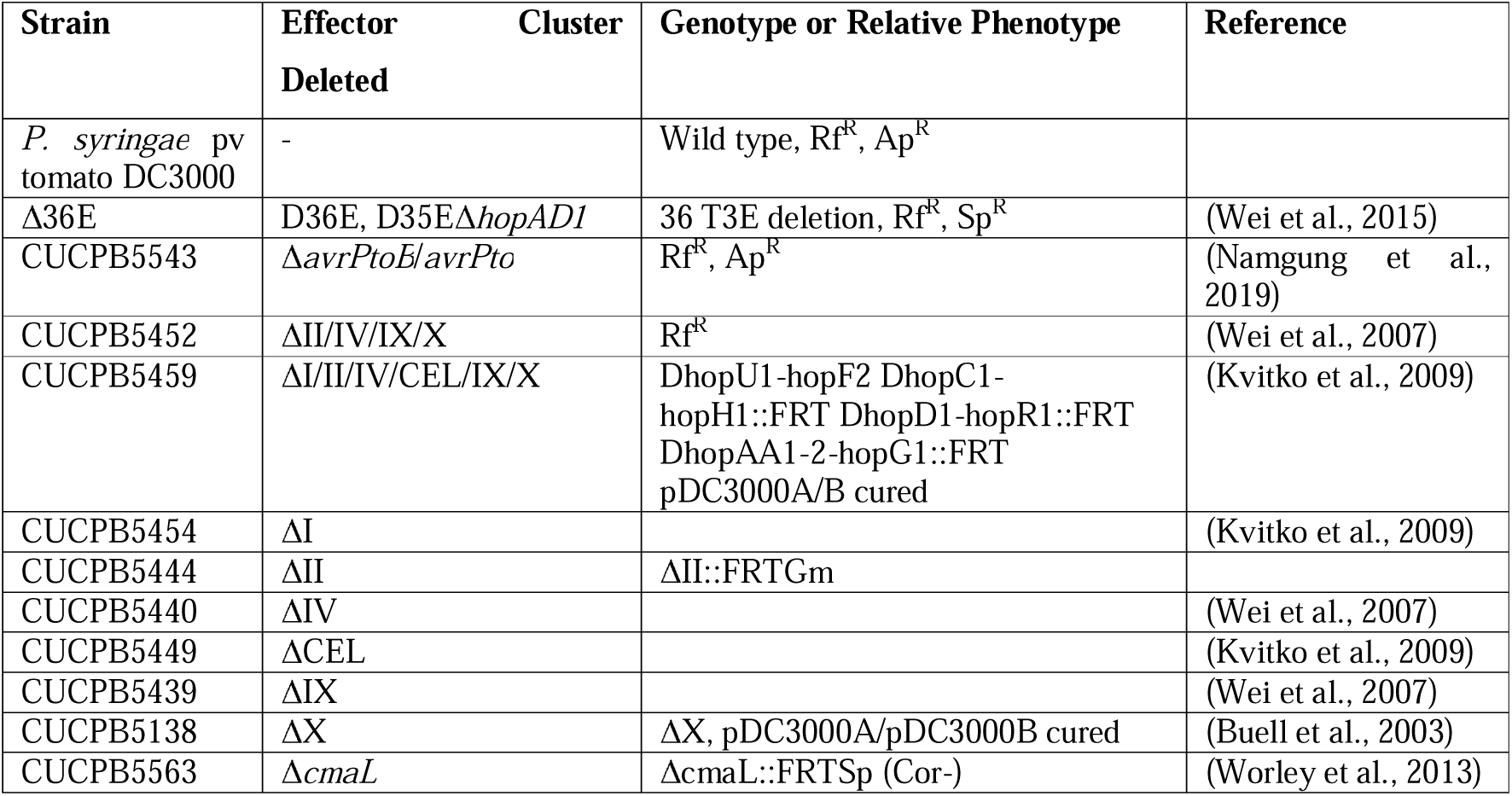
***Pseudomonas syringae* pv. tomato strains used in this study.**

| **Strain** | **Effector Cluster Deleted** | **Genotype or Relative Phenotype** | **Reference** |
|---|---|---|---|
| *P. syringae* pv tomato DC3000 | - | Wild type, Rf<sup>R</sup>, Ap<sup>R</sup> |  |
| Δ36E | D36E, D35EΔ*hopAD1* | 36 T3E deletion, Rf<sup>R</sup>, Sp<sup>R</sup> | (Wei et al., 2015) |
| CUCPB5543 | Δ*avrPtoB*/*avrPto* | Rf<sup>R</sup>, Ap<sup>R</sup> | (Namgung et al., 2019) |
| CUCPB5452 | ΔII/IV/IX/X | Rf<sup>R</sup> | (Wei et al., 2007) |
| CUCPB5459 | ΔI/II/IV/CEL/IX/X | DhopU1-hopF2 DhopC1-hopH1::FRT DhopD1-hopR1::FRT DhopAA1-2-hopG1::FRT pDC3000A/B cured | (Kvitko et al., 2009) |
| CUCPB5454 | ΔI |  | (Kvitko et al., 2009) |
| CUCPB5444 | ΔII | ΔII::FRTGm |  |
| CUCPB5440 | ΔIV |  | (Wei et al., 2007) |
| CUCPB5449 | ΔCEL |  | (Kvitko et al., 2009) |
| CUCPB5439 | ΔIX |  | (Wei et al., 2007) |
| CUCPB5138 | ΔX | ΔX, pDC3000A/pDC3000B cured | (Buell et al., 2003) |
| CUCPB5563 | Δ*cmaL* | ΔcmaL::FRTSp (Cor-) | (Worley et al., 2013) |

### Bacterial inoculation of P. syringe

*Arabidopsis* seedlings (2 weeks post-germination) were inoculated with *Pseudomonas syringae* pv tomato (DC3000) using the flood inoculation method following the protocol described by (Ishiga et al., 2017). The seedlings were grown on ½ MS agar and maintained under sterile control conditions (24 °C, 12-hour light/dark cycle, 150–200 μE m⁻²s⁻¹). Bacterial cultures were grown in KB medium supplemented with rifampicin (50 μg/ml), with additional antibiotics added as needed for mutant lines. The cultures were adjusted to a final concentration of 4 × 10 CFU/ml in sterile distilled water containing 0.025% Silwet L-77 and used immediately for flood inoculation. Following inoculation, seedlings were incubated at 24 °C, and bacterial growth was evaluated 8 , 24, 48 and 72 hours post-inoculation.

### RNA extraction and gene expression analysis by qPCR

Arabidopsis seedlings from Col-0 and the *bzip11* mutant backgrounds were inoculated with wild-type *Pseudomonas syringae* pv. tomato (DC3000) or the indicated Pst mutant strains, as described above. RNA was extracted from six Pst-infected Arabidopsis seedlings pooled per replicate, with five biological replicates per genotype × bacterial strain combination, using the RNeasy Plant Mini Kit (QIAGEN) according to the manufacturer’s instructions. The extracted RNA was treated with DNase to remove genomic DNA. First-strand cDNA was synthesized from 1 μg of total RNA using the RevertAid First Strand cDNA Synthesis Kit (Thermo Scientific™) and random hexamer primers. The resulting cDNA samples were diluted 10-fold, and 2 μl of the diluted cDNA was used as the template for qPCR in a final reaction volume of 25 μl. The reactions contained LightCycler® 480 SYBR Green Master Mix and gene-specific primers (Table S12). Quantitative PCR was performed using the CFX384 Touch Real-Time PCR Detection System (Bio-Rad). Gene expression levels were normalized against three stable housekeeping genes, Actin, YLS8, and TIP41, as recommended by (Vandesompele et al., 2002).

### RNA-seq library preparation and differential expression analysis

For RNA-seq, the experiment followed a factorial design comprising three Arabidopsis lines (Col-0, bZIP11_CRISPR, and bZIP11_TDNA), three treatments (MOCK, DC3000, and Δ36E), and four sampling times (0, 8, 24, and 48 h after inoculation, hai). For each genotype × treatment × time-point combination, six leaves were pooled per biological replicate, with four biological replicates collected. Total RNA was extracted from Arabidopsis leaves as described above. Poly(A)+ RNA was purified from total RNA using oligo(dT)-attached magnetic beads. The enriched mRNA was fragmented and used for first-strand cDNA synthesis with random hexamer primers, followed by second-strand synthesis. Paired-end libraries were prepared and sequenced by Novogene, which also performed initial library quality control. Raw sequence data were processed with the nf-core rnaseq workflow v. 3.24.0 (https://nf-co.re/rnaseq/3.24.0). In brief, adapters and low-quality sequences were removed with TrimGalore (Krueger *et al*., 2023) and rRNA sequences were filtered out with sortmeRNA (Kopylova *et al*., 2012). Cleaned reads were then quantified against the Arabidopsis ARAPORT11 transcriptome using Salmon (Patro *et al*., 2017). Transcript-level abundance estimates were imported into R with tximport and summarized at the gene level for downstream analysis (Soneson *et al*., 2015). Differential expression analysis was performed with DESeq2 (Love *et al*., 2014) to determine differentially expressed genes caused by the treatments in every cell line and at every time point. Variance-stabilized counts were used for sample-level quality assessment and visualization, including principal component analysis and heatmaps, and GO enrichment was tested for each set of differentially expressed genes using topGO (Alexa and Rahnenführer, 2023). All the code and the exact options are available on github at https://github.com/UPSCb/arabidopsis-pseudomonas/tree/main. To capture broad pathway-level shifts without imposing a differential-expression threshold, we performed gene set enrichment analysis using ranked DESeq2 statistics (Subramanian *et al*., 2005). The main GSEA contrast tested the *bZIP11*-dependent DC3000-specific response by comparing the DC3000-specific response in Col-0 with the average DC3000-specific response in the two *bzip11* mutant lines. In this contrast, the DC3000-specific response was defined relative to Δ36E, allowing the analysis to focus on transcriptional responses associated with virulent DC3000 infection rather than general bacterial exposure. Positive normalized enrichment scores indicated gene sets enriched toward the functional bZIP11 Col-0 side of the contrast, whereas negative scores indicated gene sets enriched toward the *bzip11* mutant side. GO Biological Process, Cellular Component, Molecular Function, and KEGG gene sets were tested using clusterProfiler and Arabidopsis gene annotations (Kanehisa and Goto, 2000; Yu et al., 2012). In parallel with the threshold-free GSEA, we used a focused comparative candidate-selection approach to identify genes with strong Col-0/DC3000 responses that were not similarly retained in the *bzip11* mutants or in Col-0 infected with Δ36E. Genes were first required to show strong differential expression in Col-0 during DC3000 infection relative to mock. Genes were then excluded if they showed a sizeable same-direction response in either the *bzip11* mutant line infected with DC3000 or in Col-0 infected with Δ36E. This produced time-specific Col-0/DC3000-responsive candidate gene sets that were used for heatmap visualization and downstream co-expression network analysis.

### Gene co-expression network and module enrichment analysis

The weighted gene co-expression network was built from Type III-dependent DC3000-responsive genes. This gene set was defined as the union of genes responsive to virulent DC3000 infection in Col-0 at 8, 24, or 48 h after inoculation, after removing genes that were also retained in the Col-0/Δ36E response. Variance-stabilized expression values were extracted for these genes from DC3000-infected samples only, so that the network reflected transcriptional structure during virulent infection rather than treatment separation across mock, Δ36E, and DC3000 samples. The signed co-expression network was constructed using WGCNA in R (Langfelder and Horvath, 2008). Genes and samples were checked for missing or low-quality values before network construction. We evaluated a range of soft-thresholding powers and selected β = 20, which gave the best approximation to scale-free topology within the tested range while retaining sufficient connectivity. The adjacency matrix was transformed into a topological overlap matrix, and modules were identified by hierarchical clustering followed by dynamic tree cutting with a minimum module size of 30 genes. Modules with similar eigengene profiles were merged using a merge cut height of 0.25. The gray module was retained in the output as an unassigned group but was not treated as a main biological module. For each module, we calculated the module eigengene, defined as the first principal component of expression for genes in that module. Module eigengenes were related to infection time, bZIP11 functional status, genotype group, and time-specific Col-0 versus *bzip11* mutant contrasts using Pearson correlations. To assign infection-phase labels, modules were compared across the 8, 24, and 48 h DC3000 time points and labeled according to their strongest temporal association. We also calculated module membership values, or kME, for individual genes. To test whether bZIP11 effects were detected at the gene level, we fitted models for additive time effects, additive bZIP11 status effects, Time × bZIP11 interactions, line effects, and Time × Line interactions. In addition, time-specific Col-0 versus combined *bzip11* mutant comparisons were used to rank genes within each module by bZIP11 sensitivity. To interpret module function, we performed Gene Ontology and KEGG enrichment analyses using clusterProfiler (Yu *et al*., 2012). For module-level enrichment, each non-gray module was tested against the full WGCNA gene universe using over-representation analysis for GO Biological Process terms and KEGG pathways. In parallel, we used gene set enrichment analysis to test whether GO terms or KEGG pathways were enriched among genes with high module membership within each module (Kanehisa and Goto, 2000; Subramanian et al., 2005). To focus specifically on bZIP11-associated effects within modules, we also performed time-specific bZIP11-effect GSEA. For this analysis, genes were ranked within each module and time point using the direction and strength of the Col-0 versus *bzip11* mutant effect. Positive enrichment indicated terms associated with higher expression in functional bZIP11 Col-0, whereas negative enrichment indicated terms associated with higher expression in the *bzip11* mutant group.

For network visualization, we exported a focused Cytoscape network from the completed WGCNA output. Priority nodes were selected using three criteria: time-specific bZIP11 effect, module membership, and Col-0 versus mutant effect size. Co-expression edges were calculated from variance-stabilized expression values across DC3000-infected samples and were restricted to strong within-module correlations. The resulting node and edge attributes were exported as a GraphML file and visualized in Cytoscape (Shannon *et al*., 2003). This network was used as a visual summary of connected bZIP11-sensitive candidate genes within Type III-dependent infection modules, not as evidence of direct bZIP11 regulation.

### Targeted GC-MS and LC-MS metabolite profiling and differential abundance analysis

Metabolite profiling was performed on material collected from the same infection experiment used for transcriptome analysis. The experiment followed a factorial design comprising three Arabidopsis genotypes (Col-0, bZIP11_CRISPR, and bZIP11_TDNA), three treatments (MOCK, DC3000, and Δ36E), and three sampling times (8, 24, and 48 h after inoculation, hai). Six biological replicates were collected for each genotype × treatment × time-point combination, with 5–6 seedlings pooled per biological replicate. Samples were rapidly frozen and ground with metal beads, and approximately 20 mg fresh-frozen tissue was weighed under cryogenic conditions for metabolite extraction. Metabolites were extracted according to Gullberg et al. (2004) by adding 1000 µL chloroform:water:methanol (20:20:60, v/v/v) containing internal standards for GC-MS and LC-MS analysis. Samples were homogenized with a tungsten bead at 30 Hz for 3 min, after which the bead was removed, and the samples were centrifuged at 4 °C and 18,620 × g for 10 min. For LC-MS analysis, 200 µL of the supernatant was transferred to an LC plate and evaporated to dryness under a nitrogen stream at 30 °C. For GC-MS analysis, 50 µL of the supernatant was transferred to microvials and evaporated to dryness in a vacuum concentrator. Samples were stored at −80 °C until analysis. Extraction blanks were prepared in parallel. Aliquots of the remaining supernatants were pooled to generate quality-control (QC) samples, which were injected at regular intervals to monitor analytical performance. Samples were analyzed in batches according to a randomized run order for both GC-MS and LC-MS.GC-TOF-MS derivatization and analysis were performed as described by Gullberg et al. (2004). Dried samples were derivatized with 30 µL methoxyamine (15 µg/µL in pyridine) followed by 60 µL of a 1:1 mixture of MSTFA containing 1% TMCS and heptane containing methyl stearate (15 ng/µL). One microliter of derivatized sample was injected in splitless mode into an Agilent 7890B gas chromatograph equipped with a 10 m × 0.18 mm fused-silica capillary column with a 0.18 µm Rxi-5 Sil MS stationary phase and coupled to a Pegasus BT time-of-flight mass spectrometer. The carrier-gas flow rate was 1 mL min⁻¹. The column temperature was held at 70 °C for 2 min, increased by 40 °C min⁻¹ to 320 °C, and held for 2 min. Mass spectra were acquired by electron ionization at 70 eV over an m/z range of 50–800 at 30 spectra s⁻¹. For UHPLC-QTOF-MS analysis, dried extracts were re-suspended in methanol and water and analyzed separately in positive and negative ionization modes. Chromatographic separation was performed using an Agilent 1290 Infinity UHPLC system equipped with an Acquity UPLC HSS T3 C18 column (2.1 × 50 mm, 1.8 µm) and VanGuard precolumn (2.1 × 5 mm, 1.8 µm) maintained at 40 °C. The mobile phases consisted of water containing 0.1% formic acid (A), and acetonitrile:2-propanol (75:25, v/v) containing 0.1% formic acid (B), with a flow rate of 0.5 mL min⁻¹. Two microliters of each sample were injected. Detection was performed using an Agilent 6546 Q-TOF mass spectrometer equipped with a jet-stream electrospray ion source. Data were acquired in centroid mode over an m/z range of 70–1700 at 4 scans s⁻¹.

GC-MS data preprocessing included baseline correction, chromatogram alignment, data compression, and multivariate curve resolution in MATLAB R2025a. Extracted mass spectra were annotated by comparison of retention indices and mass spectra with reference libraries (Schauer *et al*., 2005), with additional spectral comparison performed using NIST MS 2.2. LC-MS data were processed using targeted and untargeted workflows. Targeted feature extraction was performed using Agilent MassHunter Profinder version B.10.0.2 with an in-house LC-MS library generated primarily from authentic standards analyzed under identical chromatographic and mass-spectrometric conditions. Additional plant- and Arabidopsis-specific metabolites, for which authentic standards were not commercially available, were annotated based on previously published work (Davoine et al., 2017; Papazian et al., 2019; Strehmel et al., 2014). Metabolite annotations were assigned based on accurate mass, retention time, mass-spectral information, and comparison with authentic standards or reference libraries, where available.

The resulting metabolite abundance matrix was analyzed in R version 4.5.0 (R Core Team, 2025). Metabolite values were log2-transformed after adding a small pseudocount, and the overall structure of the dataset was first examined to determine how genotype, treatment, and infection stage contributed to metabolite variation. For differential abundance analysis, metabolite responses were calculated at 8, 24, and 48 hai as DC3000 relative to mock within each genotype. In Col-0, the Δ36E response was analyzed in parallel to identify metabolites that also changed in response to the type III effector-depleted strain. To focus on DC3000-associated responses, a metabolite was excluded from genotype comparison only when the Δ36E response in Col-0 was significant, occurred in the same direction as the Col-0 DC3000 response, and reached at least half of the Col-0 DC3000 response size. The remaining metabolites were then compared between Col-0 and the two *bzip11* mutant lines using limma-based differential testing (Ritchie et al., 2015; Smyth, 2004). Metabolites were classified using both statistical support and effect size, with false-discovery-rate-adjusted P values ≤ 0.05 and log2 fold change ≥ 1 used as the main thresholds (Benjamini and Hochberg, 1995). Response classes described whether the DC3000-induced change was retained, weakened, or lost in the mutants, stronger in the mutants, reversed between Col-0 and mutants, or specific to one genotype. For the focused metabolite set, only metabolites showing support in both *bzip11* mutant lines were retained.

All statistical analyses and data visualization were performed in R version 4.5.0 (R Core Team, 2025). For bacterial growth, qPCR-based gene expression, and other low-dimensional datasets, differences among treatments or genotypes were analyzed using parametric tests appropriate to the experimental design. Planned pairwise comparisons were evaluated using Student’s t-tests, whereas experiments involving more than two groups were analyzed by analysis of variance followed by Tukey’s honestly significant difference test for post hoc comparisons (Student, 1908; Tukey, 1949). Unless otherwise stated, statistical significance was defined at P < 0.05. Exact tests, replicate numbers, and group comparisons are indicated in the relevant figure legends.

## Ethics approval and consent to participate

Not applicable. This study did not involve human participants or animal experiments requiring ethical approval.

## Author contributions

JC, BK, and JH planned and designed the experiments; JC performed the experiments and data collection. JC and JH analyzed and interpreted the data. JC and JH drafted the manuscript, and all authors contributed to editing and revising the manuscript. All authors read and approved the final manuscript.

## Acknowledgment

We thank Dr. Christoph Wieste, Würtzburg University for sharing biological material prior to publication, the Swedish Metabolomics Centre (SMC) for providing metabolomics analysis and bioinformatic support from Dr. Edoardo Piombo.

