## Supplementary material for "bZIP11 promotes bacterial susceptibility to *Pseudomonas syringae* and is associated with modulating late host metabolic reprogramming in *Arabidopsis*": Fig S1 to S6

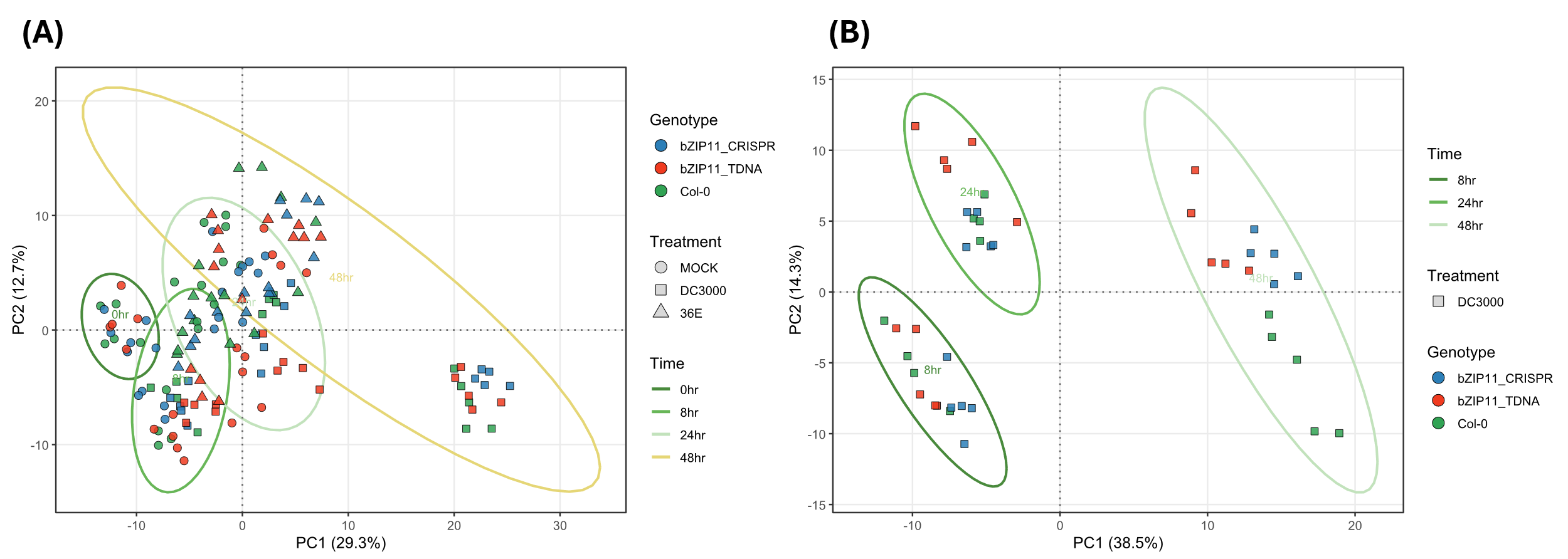
**FigureS1: Infection phase dominates PCA structure of metabolite profiles and infection-response signatures across bZIP11 genotypes.** (A) PCA of metabolite profiles across genotypes (Col-0, bZIP11_CRISPR, bZIP11_T-DNA), treatments (mock, DC3000, Δ36E), and time points. Points represent individual samples; colours denote genotype and symbols denote treatment. Ellipses indicate timepoint groupings, highlighting progressive temporal separation, with the largest shift at 48 hai. (B) PCA of infection response profiles (DC3000 vs time-matched mock). Separation is dominated by time, indicating that infection-driven metabolic pools differ strongly between early and late phases.

**Figure S2. Principal component analysis of VST-transformed transcriptome profiles.**

PCA was performed using variance-stabilised transformed expression values across all samples. Samples are coloured by treatment and shaped by genotype, with separate panels for 8, 24, and 48 h after inoculation. (A) PC1 versus PC2 and (B) PC1 versus PC3. PC1 explained 44.1% of the total variance, while PC2 and PC3 explained 30.6% and 7.2%, respectively. Ellipses show treatment-level grouping within each time point. PERMANOVA indicated a significant treatment effect within each time point (FDR = 0.001).

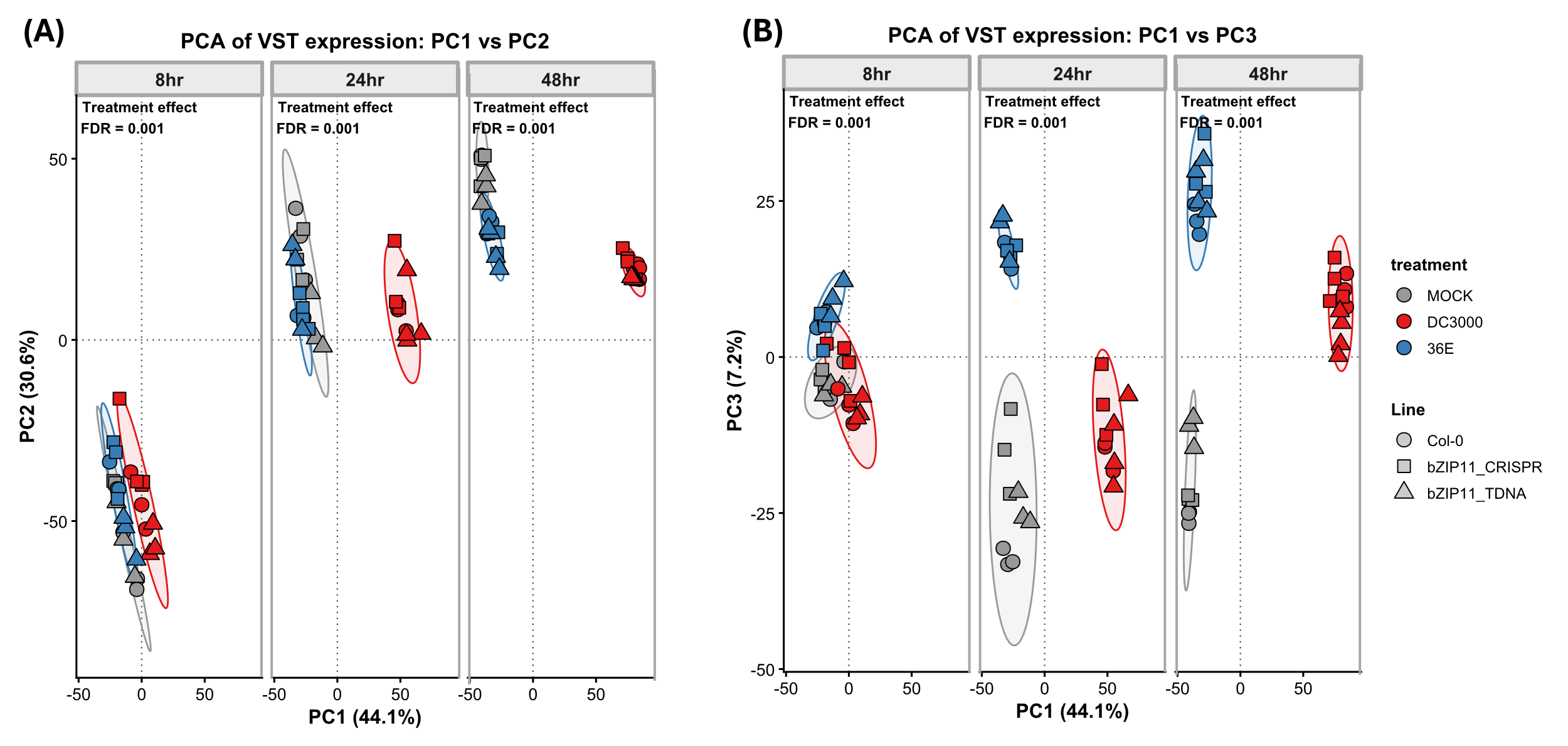

**Figure S3: Expression patterns of Col-0/DC3000-specific candidate genes retained after shared-response exclusion at 8 h after inoculation.** Genes were selected for strong differential expression in Col-0 during DC3000 infection and excluded if they showed a sizeable same-direction response in Col-0/Δ36E or in either bzip11 mutant line during DC3000 infection. Rows represent candidate genes and columns represent the differential-expression contrasts used for selection. Colour indicates log2 fold-change, with green showing reduced expression and brown showing increased expression. Gene annotations are shown alongside the heatmaps.

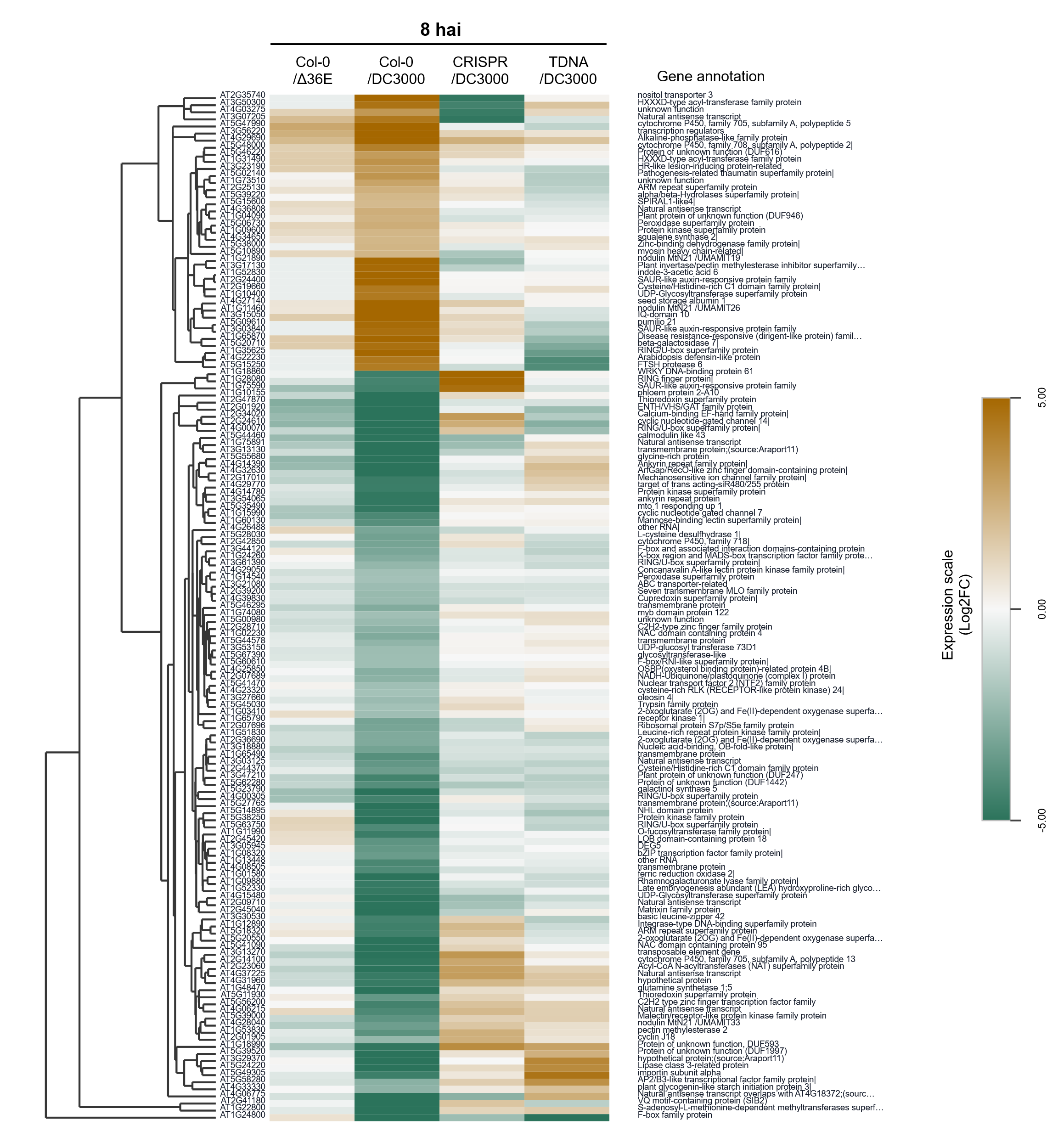

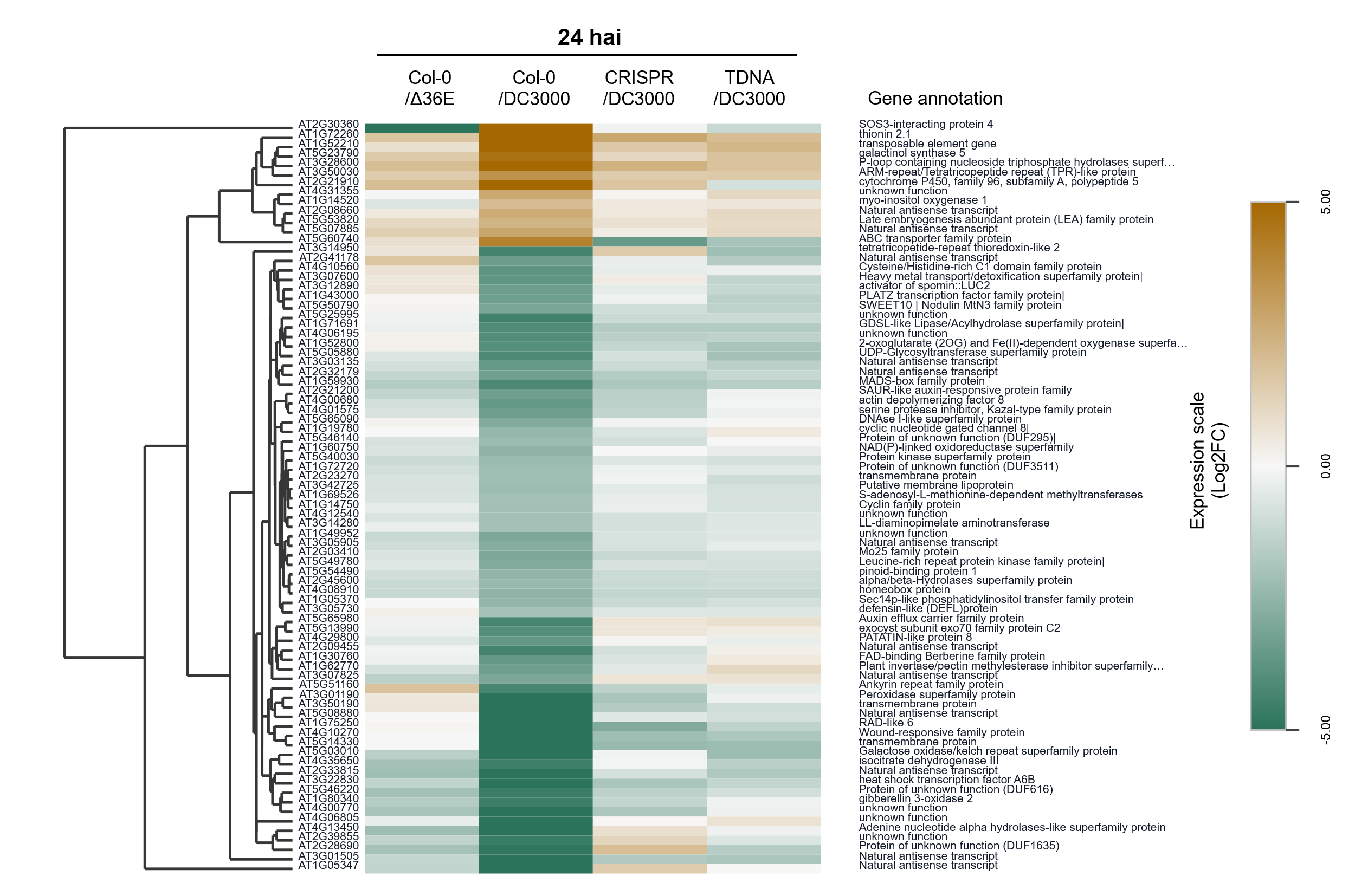
**Figure S4: Expression patterns of Col-0/DC3000-specific candidate genes retained after shared-response exclusion at 24h after inoculation.** Genes were selected for strong differential expression in Col-0 during DC3000 infection and excluded if they showed a sizeable same-direction response in Col-0/Δ36E or in either bzip11 mutant line during DC3000 infection. Rows represent candidate genes and columns represent the differential-expression contrasts used for selection. Colour indicates log2 fold-change, with green showing reduced expression and brown showing increased expression. Gene annotations are shown alongside the heatmaps.

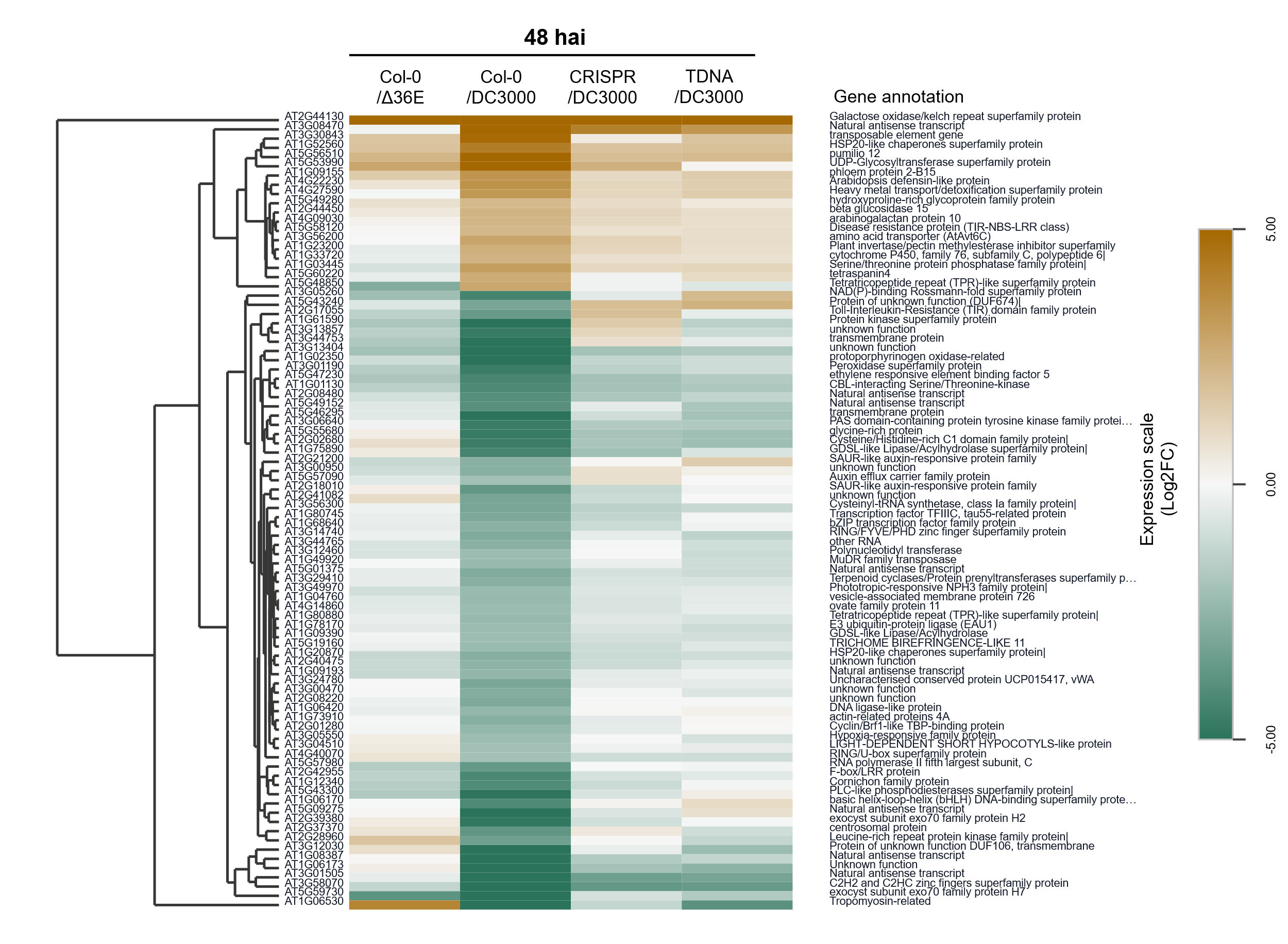
 **Figure S5: Expression patterns of Col-0/DC3000-specific candidate genes retained after shared-response exclusion at 48h after inoculation.** Genes were selected for strong differential expression in Col-0 during DC3000 infection and excluded if they showed a sizeable same-direction response in Col-0/Δ36E or in either bzip11 mutant line during DC3000 infection. Rows represent candidate genes and columns represent the differential-expression contrasts used for selection. Colour indicates log2 fold-change, with green showing reduced expression and brown showing increased expression. Gene annotations are shown alongside the heatmaps.

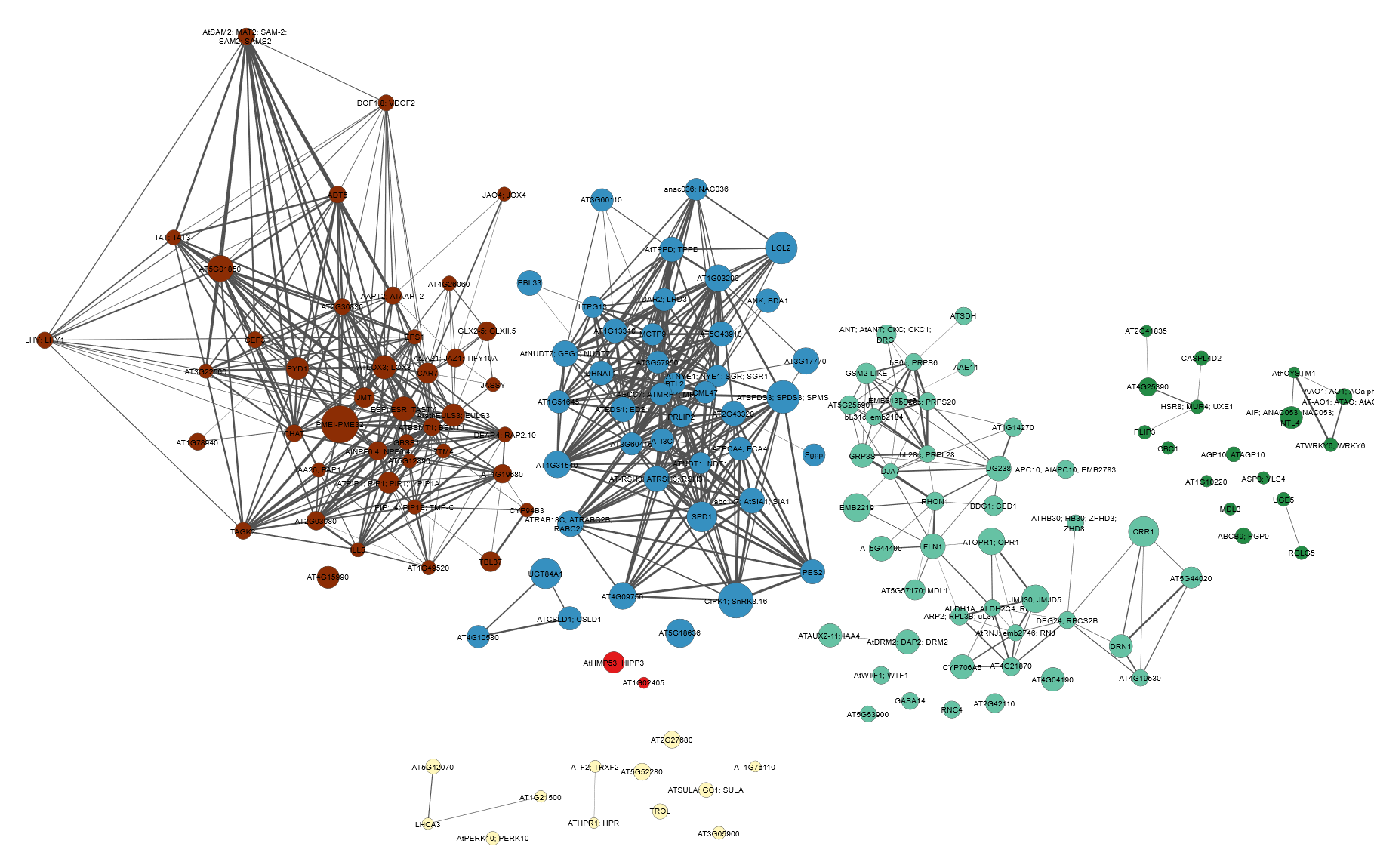
**Figure S6. Cytoscape network of priority bZIP11-sensitive genes within the Type III-dependent WGCNA network.** Nodes represent priority genes selected from the WGCNA output using time-specific bZIP11 effect, module membership, and Col-0 versus mutant effect size. Node colour indicates WGCNA module assignment, and node size reflects module membership strength. Edges represent co-expression relationships among selected genes, calculated from DC3000-infected samples across 8, 24, and 48 h after inoculation.
